# FragPro for local user-guided PROTAC segmentation

**DOI:** 10.64898/2026.12.18.775316

**Authors:** Olivia K. Cullen, Avner Schlessinger

## Abstract

Proteolysis-targeting chimeras (PROTACs) are bifunctional molecules that recruit an E3 ubiquitin ligase to a target protein, thereby promoting its ubiquitination and proteasomal degradation. Preparing large datasets of PROTAC components (i.e., warhead, linker, and E3 ligand) for rational design and machine learning is challenging: assigning boundaries between the components can require hours of manual curation, and annotators may draw different boundaries for the same molecule. Using 1,100 manually annotated PROTACs, we developed FragPro, a publicly available machine learning framework that accurately segments unlabeled PROTACs into their constituent components, with its graph neural network ranking an accepted decomposition first for 80.9% of test molecules and within its top five for 94.5%. With a local interactive application for reviewing, selecting, or modifying predicted decompositions and exporting component assignments, FragPro helps medicinal and computational chemists curate annotated datasets and train machine learning models to guide the design of new degraders.

## INTRODUCTION

Many disease-associated proteins remain difficult to target with traditional small molecule inhibitors. Proteolysis-targeting chimeras (PROTACs) offer an alternative approach to occupancy-based inhibition by recruiting an E3 ubiquitin ligase to a protein of interest, promoting ubiquitination and subsequent degradation through the ubiquitin–proteasome system.^1,2^ PROTACs do not need to directly inhibit a protein’s function, thereby expanding the range of therapeutically accessible targets.^3^ Even ligands with relatively weak binding affinity can serve as effective warheads for PROTAC-mediated degradation.^4^ The clinical development of PROTACs and the FDA approval of vepdegestrant (ARV-471) underscore the potential of this modality.^5-8^

Despite their promise, PROTACs are challenging to design. Each molecule comprises three components, including a target-binding ligand (warhead), an E3 ubiquitin ligase-binding ligand (E3 ligand), and a linker connecting the two. Effective formation of the target-PROTAC-ligase ternary complex depends on interdependent factors, including warhead affinity, linker geometry, conformational flexibility, and the relative orientation of the proteins.^9^ Effective design requires balancing the properties and interactions of these components.^10,11^

To accelerate the design and testing of effective PROTACs, machine learning has increasingly been applied to guide their development.^12-15^ The modularity of PROTAC structures provides a natural framework for computational analysis and design, and explicit component-level representations support several applications of machine learning. For example, generative approaches such as PROTAC-RL use specified molecular components and attachment points to guide molecular generation.^12^ Predictive models such as DeepPROTACs use information about individual components, alongside other molecular and biological features, to predict degradation activity.^13^ Beyond model development, component-level representations facilitate systematic comparisons of PROTAC datasets, allowing the properties of warheads, linkers, and E3 ligands to be examined separately. The largest publicly available dataset of PROTACs is PROTAC-DB, which catalogs over 6,000 PROTACs.^16^ However, consistent atom-level assignments delineating the warhead, linker, and E3 ligand are not available in this database.

Because such annotations are not broadly available, preparing PROTAC data for model training or analysis requires manual curation or substructure matching against collections of known components. This can be a time-consuming process. Additionally, structural variation and differences in how attachment groups are represented can complicate substructure matching and ultimately necessitate further manual review.^17^

Existing approaches, including PROTAC-Splitter^17^ and Bellerophon,^18^ have begun to address automated PROTAC segmentation, though key questions remain. Two important considerations when assessing PROTAC segmentation are how well such methods generalize across diverse structures and additionally how they address ambiguity in component boundaries. For many PROTACs, adjacent bonds may represent reasonable alternative boundaries between components. Previous methods treat a single reference decomposition as correct and therefore do not account for alternative boundary assignments when assessing predictions. Retaining multiple acceptable decompositions allows both model training and evaluation to account for this ambiguity.

We introduce FragPro, a machine learning framework trained with multiple accepted boundary assignments that ranks candidate decompositions by predicted acceptability. Using a manually annotated dataset of 1,100 PROTACs, we compared atom-property, Morgan fingerprint, and graph neural network (GNN) representations and evaluated recovery of accepted decompositions among ranked recommendations. The GNN recovered an accepted decomposition as the top-ranked prediction for 80.9% of test molecules and within the top five predictions for 94.5%. An accompanying local application allows users to review and modify predictions and export component annotations for downstream modeling and analysis.

## METHODS

### Data curation and annotation

We downloaded PROTAC structures in SMILES format from PROTAC-DB^16^ on January 16, 2025. Following canonicalization and removal of duplicates, the dataset comprised 6,113 unique PROTAC molecules for 441 protein targets. We randomly selected a subset of 1,100 PROTACs (228 targets) for manual annotation and model development; we refer to this collection as the manually annotated dataset moving forward. We then divided each molecule into a warhead, linker, and E3 ligand, annotating junction bonds using commonly observed attachment points identified from the warhead and E3 ligand datasets. We retained multiple acceptable decompositions where component boundaries were ambiguous.

To create representative training, validation, and test sets, molecules were grouped by warhead similarity, E3 ligase, and linker length. Using RDKit (version 2025.9.3),^19^ warheads were represented using 2,048-bit Morgan fingerprints with a radius of 2 and no chirality information.^20^ Unique fingerprints were clustered using average-linkage agglomerative clustering with Tanimoto distance. The number of clusters was selected by comparing mean silhouette scores^21^ across 10– 400 clusters in increments of 10, resulting in 300 warhead clusters. Warheads with identical fingerprints were assigned to the same cluster.

PROTACs were grouped by warhead cluster, E3 ligase, and number of linker atoms. Molecules within each group were allocated toward an 80/10/10 training, validation, and test split, with remaining molecules randomly assigned to meet the overall split sizes. This produced 880 training, 110 validation, and 110 test molecules using a fixed random seed. Warhead clusters could occur in multiple sets, allowing evaluation on molecules drawn from similar structural distributions.

### Problem formulation and candidate generation

PROTAC segmentation was formulated as binary classification of candidate decompositions. Here, segmentation denotes assigning atoms to the warhead, linker, and E3 ligand; a candidate decomposition is one proposed assignment of all atoms to these three components, and an annotation is a recorded reference assignment. Each molecule can therefore have many candidate decompositions. The model received structural features describing the molecule and proposed decomposition and returned a score indicating its acceptability. Candidates were ranked within each molecule, and the highest-scoring candidate was selected as the predicted decomposition. Candidate decompositions were generated by removing pairs of non-ring bonds that produced three connected fragments. The fragment connected to both removed bonds was designated as the proposed linker, and both assignments of the outer fragments to warhead and E3 ligand were considered. Negative sampling included proportionately more difficult negatives involving a junction shifted to an adjacent bond or reversed warhead and E3 ligand assignments, together with randomly selected candidates from the remaining negative pool.

### Feature generation and model input

#### Atom-property model

Atoms were represented using 23 features encoding element, degree, hydrogen count, formal charge, hybridization, aromaticity, and ring membership, calculated using RDKit.^19^ Element identity was encoded using the elements observed in the training set (B, C, N, O, F, P, S, Cl, Br, and I), with an additional category for elements absent from that set.

#### Morgan fingerprint (Morgan) model

The 23 atom-property features were supplemented with a 2,048-bit Morgan fingerprint centered on each atom, using a radius of 2 and no chirality information, yielding 2,071 features per atom.^20^ Fingerprints were calculated on the intact PROTAC so that junction atoms retained information about their surrounding chemical environments across proposed fragment boundaries.

#### Graph neural network (GNN) model

PROTACs were represented as molecular graphs, with atoms as nodes and bonds as edges. Nodes used the same atom-property features described above, while edge features included bond type, conjugation, and ring membership.

### Model architecture and training

Each encoder transformed atom features into learned numerical vectors, termed atom embeddings. For the atom-property and Morgan models, a shared linear projection followed by rectified linear unit (ReLU) activation embedded each atom independently. For the GNN, the encoder used graph isomorphism network layers incorporating edge features (GINE),^22,23^ with residual connections, layer normalization, and ReLU activation. Message passing updated each atom’s embedding using neighboring atom embeddings and bond features. Residual connections added the previous embedding to each layer’s update. Embeddings from the initial projection and all message-passing layers were concatenated and projected into a final embedding.

All three models (atom-property, Morgan, and GNN) used the same procedure to construct candidate representations. Component embeddings were obtained by pooling: calculating the sum and mean of the atom embeddings separately for the proposed warhead, linker, and E3 ligand. These were concatenated with the embeddings of the four junction endpoints (the two atoms at each proposed cut bond), the features of the two junction bonds, and the three component atom counts. After hyperparameter tuning, the selected atom-property and Morgan models used 128-dimensional atom embeddings, yielding 1,297 features per candidate decomposition. The selected GNN used 64-dimensional atom embeddings, yielding 657 features per candidate decomposition (Figure 1). A fully connected classifier with hidden layers of 256 and 64 units, ReLU activation, dropout, and a single output logit scored each candidate. Classifier weights were trained independently for each model.

**Figure 1.**
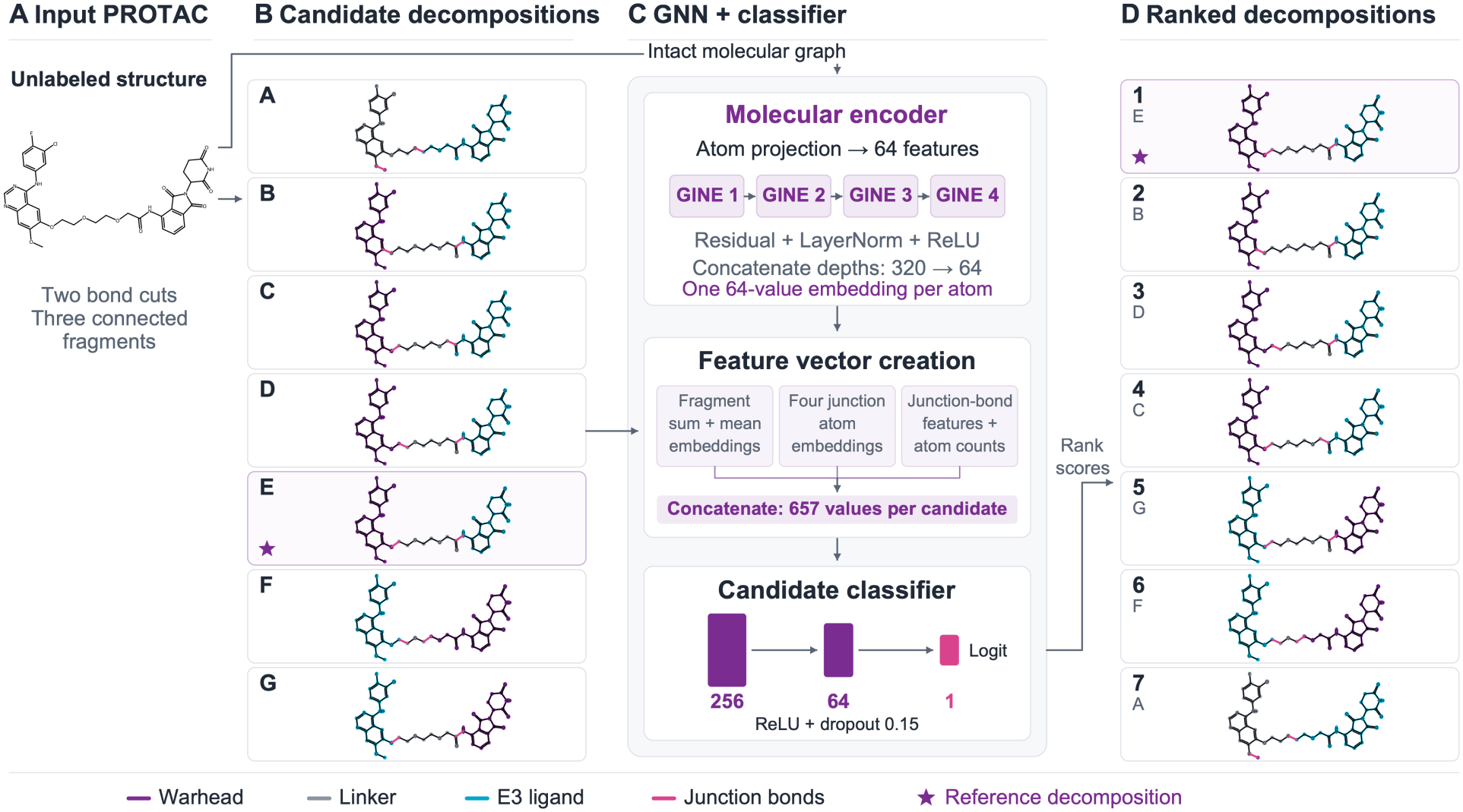
FragPro candidate-ranking workflow. (A) An intact PROTAC is supplied without component labels. (B) Pairs of non-ring bond cuts (potential decompositions) define three connected fragments. Both assignments of the outer fragments to warhead and E3 ligand are considered. Seven illustrative candidate decompositions, labeled A–G, are shown. Purple, gray, and cyan identify the proposed warhead, linker, and E3 ligand; pink marks the two cut bonds. The purple star identifies the correct decomposition E. (C) The intact graph is processed by four graph isomorphism network layers incorporating edge features (GINE). Each layer combines neighboring atom and bond information, followed by a residual connection, layer normalization (LayerNorm), and rectified linear unit (ReLU) activation. The initial and four layer embeddings are concatenated (320 values) and projected to 64 values per atom. Component sums and means, four junction-atom embeddings, two junction-bond feature vectors, and three atom counts form a 657-value candidate vector. The classifier has hidden layers of 256 and 64 units and one output score (logit); ReLU and dropout of 0.15 are applied after each hidden layer. (D) Candidates are ordered by decreasing score: numbers indicate ranks, and letters identify the corresponding candidates in (B).

Models were implemented using PyTorch^24^ and PyTorch Geometric^25^ and trained using binary cross-entropy loss and the AdamW optimizer.^26^ Candidate losses were averaged within each molecule and then across the molecules in a batch. For each model, we evaluated 12 hyperparameter configurations: one prespecified configuration and 11 combinations sampled at random from predefined values, varying embedding dimension, learning rate, dropout, batch size, weight decay, negative-sampling, and gradient-clipping threshold. The GNN search also varied encoder depth. Training allowed up to 100 epochs, with early stopping after 20 epochs without improvement in validation top-1 accuracy; top-1 accuracy was defined as the proportion of molecules whose highest-scoring candidate matched any accepted decomposition. Validation ranked all candidate decompositions for each molecule. Top-1 was used to select model checkpoints and hyperparameters. The test set was reserved for final performance evaluation after parameter optimization. The selected architecture and training settings for each model are reported in Supplementary Table 1.

To assess whether junction information alone was sufficient for decomposition prediction, each model was retrained from random initialization using only the four ordered junction-atom embeddings as classifier inputs. Both the encoder and classifier were trained using the original validation-selected hyperparameters, with checkpoints selected by validation top-1 accuracy.

### Performance evaluation and statistical analysis

Model comparisons used binary top-1, top-3, and top-5 success outcomes for the same 110 molecules in the test set. For each pair of fixed, validation-selected models, 95% percentile bootstrap confidence intervals for accuracy differences were obtained from 20,000 resamples of molecules with replacement.^27^ The interval endpoints were the 2.5th and 97.5th percentiles of the resampled differences. Differences were considered statistically significant when their 95% paired-bootstrap intervals excluded zero. Individual top-k accuracies were summarized using 95% Wilson intervals.^28^

For feature sensitivity, repeated perturbation effects were averaged within each molecule before resampling molecules to obtain 95% percentile bootstrap intervals. Full-input and junction-only accuracies and their paired differences were estimated using 10,000 molecule resamples; the same zero-exclusion criterion determined significance. Receiver operating characteristic (ROC) and precision–recall curves were calculated by pooling all candidate-decomposition scores across test molecules. Each candidate received weight 1/N for a molecule with N candidates, so each molecule contributed equal total weight. Area under the ROC curve (AUROC) and average precision summarized these weighted curves. The precision–recall baseline was the weighted proportion of accepted candidates: the mean, across molecules, of the number of accepted decompositions divided by the total number of candidates (0.00428).

## RESULTS

### Ranking performance and recovery of accepted alternatives

FragPro was evaluated on 110 held-out molecules from the manually annotated dataset, using all accepted decompositions recorded for each molecule. Each of the three models scores the possible decompositions of each PROTAC and orders them from highest to lowest score. Performance was evaluated on the test set by determining whether the top-k ranked predictions included an accepted manual annotation (Figure 2). Top-1 accuracy measures the proportion of PROTACs for which the model’s highest-scoring prediction matches any accepted annotation. Top-3 and top-5 accuracy measure the proportion for which at least one accepted decomposition appears among the first three or five predictions, respectively.

**Figure 2.**
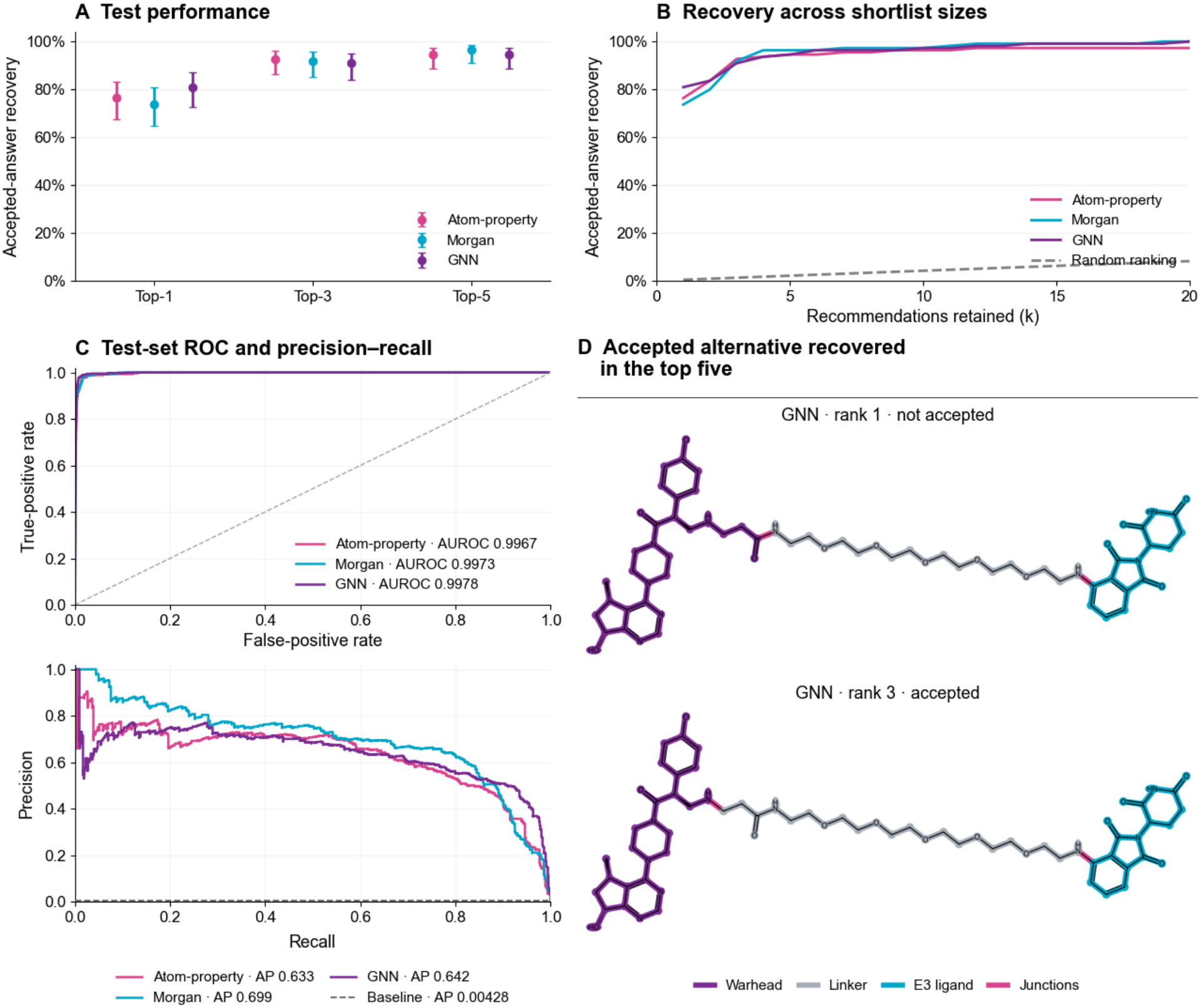
Performance and ranked prediction on the test set. Pink, cyan, and purple denote the atom-property, Morgan, and GNN models, respectively. (A) Top-1, top-3, and top-5 recovery; error bars are 95% Wilson confidence intervals.^28^ (B) Recovery as k increases; the dashed line gives expected recovery if decompositions were ranked randomly. (C) ROC and precision–recall curves distinguish accepted from unaccepted candidate decompositions across all test molecules. AUROC is the area under the ROC curve; AP is average precision. The dashed PR baseline (0.00428) is the mean fraction of accepted candidates per molecule. (D) The GNN’s highest-scoring decomposition (rank 1, top structure) and an accepted decomposition ranked third (bottom structure) for the same molecule. The predictions differ at the warhead–linker junction. Purple, gray, cyan, and pink denote warhead, linker, E3 ligand, and cut bonds. No pairwise accuracy difference excluded zero in its 95% confidence interval, calculated by resampling the same molecules for both models 20,000 times.

The GNN achieved the highest observed top-1 accuracy of 80.9% (89/110 molecules), compared with 76.4% (84/110) for the atom-property model and 73.6% (81/110) for the Morgan model (Figure 2A). The GNN exceeded the atom-property and Morgan models by 4.55 percentage points (95% paired-bootstrap CI, −2.73 to 12.73) and 7.27 percentage points (95% paired-bootstrap CI, −0.91 to 15.45), respectively. Neither difference was statistically significant. Retaining additional recommendations increased accepted-answer recovery for all three models. An accepted decomposition appeared within the first five recommendations for 94.5% of test molecules with both the GNN and atom-property models (104/110) and 96.4% with the Morgan model (106/110; Figure 2B). None of the pairwise differences at top-1, top-3, or top-5 excluded zero in their 95% paired-bootstrap intervals.

ROC and precision–recall curves were calculated across all test-set candidate decompositions, with each molecule assigned equal total weight. All three models showed a strong ability to separate accepted from unaccepted candidate decompositions, with AUROC values of 0.9967, 0.9973, and 0.9978 for the atom-property, Morgan, and GNN models, respectively (Figure 2C). Precision–recall analysis revealed greater differences, with the Morgan model achieving the highest average precision (0.699), followed by the GNN (0.642) and atom-property model (0.633). All models substantially exceeded the baseline performance of 0.00428, calculated as the mean fraction of accepted candidates per molecule (0.428%). Distinguishing accepted from unaccepted candidate decompositions does not necessarily ensure that an accepted decomposition receives the highest score within each molecule; accordingly, the GNN achieved higher observed top-1 accuracy than the Morgan model despite its lower average precision.

In the illustrated molecule, the GNN’s highest-scoring decomposition places the warhead–linker junction at a different bond from the manually annotated junction, whereas its third-ranked decomposition matches an accepted annotation (Figure 2D). Both predictions retain the same E3 ligand assignment. This example shows how a short list can recover an accepted boundary even when the first recommendation does not match the annotation.

### Feature analysis: contributions of junction and component representations

To assess which information supported prediction, we grouped each candidate decomposition’s features into component embeddings (the sum and mean atom embeddings for the warhead, linker, or E3 ligand), junction-atom embeddings (the four atom vectors at the two proposed cut bonds), explicit junction-bond features, and component atom counts. We perturbed these groups within each molecule and measured the decrease in test top-1 accuracy. Perturbing junction-atom embeddings produced the largest decrease for each model (Figure 3A). The E3 ligand and linker component embeddings also contributed substantially, whereas perturbing explicit junction-bond features produced comparatively small changes, particularly for the GNN. We separately perturbed raw atom and bond features, such as element, hydrogen count, and bond type, before recalculating embeddings (Figure 3B). GNN predictions were especially sensitive to hydrogen count, which helps distinguish local substitution and valence patterns.

**Figure 3.**
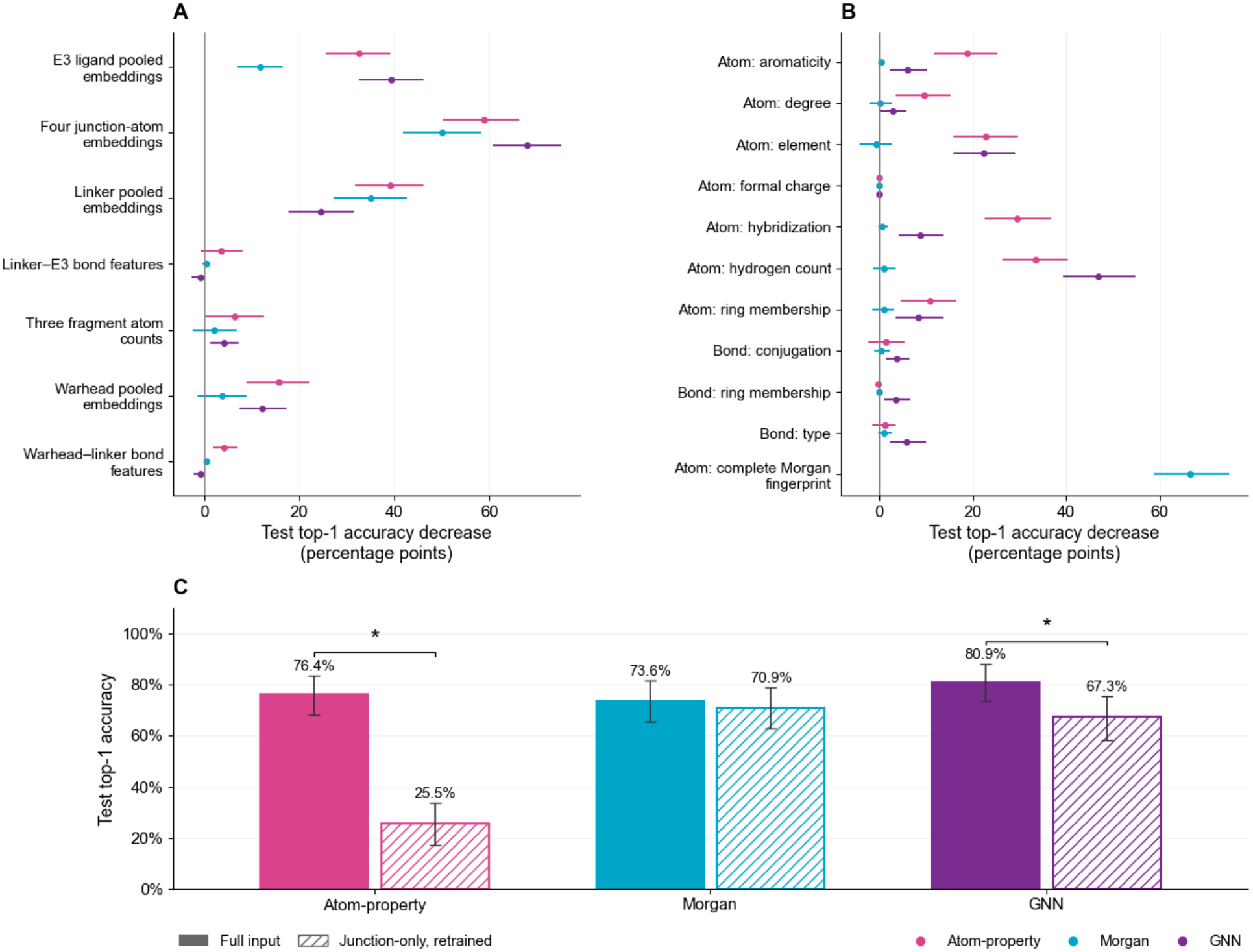
Feature sensitivity and junction-only retraining. Pink, cyan, and purple denote the atom-property, Morgan, and GNN models, respectively. (A, B) Mean decreases in test top-1 accuracy after within-molecule permutation of candidate-representation groups (A) or raw atom/bond feature groups followed by encoder reevaluation (B). Horizontal error bars are 95% percentile molecule-bootstrap confidence intervals, calculated after averaging repeated perturbation effects within each molecule. (C) Full-input (solid bars) and junction-only (hatched bars) test accuracy; vertical error bars are 95% percentile bootstrap confidence intervals from 10,000 resamples of 110 test molecules. Full and junction-only predictions remain paired within each resample. Asterisks indicate that the 95% paired-bootstrap interval for the accuracy difference excludes zero. Intervals are unadjusted and describe test-molecule sampling, not training-run variability.

To examine the predictive utility of the junction endpoints, each model was retrained from random initialization using only the four endpoint embeddings as classifier inputs. Both the encoder and classifier were retrained using the hyperparameters selected for the original models based on validation-set performance. Test top-1 accuracy decreased from 76.4% to 25.5% for the atom-property model, which embeds atoms using only their individual properties, from 73.6% to 70.9% for the Morgan model, and from 80.9% to 67.3% for the GNN (Figure 3C). The decreases were 50.91 percentage points for the atom-property model (95% paired-bootstrap CI, 41.82 to 60.00), 2.73 for Morgan (−5.45 to 10.91), and 13.64 for the GNN (5.45 to 21.82). The atom-property and GNN decreases were statistically significant by the paired-bootstrap criterion, whereas the Morgan decrease was not. The GNN and Morgan junction embeddings, which incorporated molecular-neighborhood information, retained substantially more predictive ability than embeddings constructed from isolated atom properties.

### Annotation agreement and external evaluation

Manual annotation of our dataset was guided by the warhead and E3 ligand structures available for download from PROTAC-DB. During manual annotation, variation in the boundaries used to define these components became apparent. For example, ring systems included within a warhead in one representation were assigned to the linker in another, while carbonyl groups and other attachment groups were variably included within the ligand or the linker. These observations indicated that more than one decomposition could reasonably describe a given PROTAC and motivated the inclusion of multiple accepted decompositions where appropriate.

We therefore assessed consistency of annotation conventions by comparing our manual annotation dataset with the published reference dataset accompanying PROTAC-Splitter, a framework using transformer and graph-based XGBoost models to segment PROTACs.^17^ The external annotations were generated primarily through dictionary-based substructure matching, with additional manual curation. The two datasets contained 610 overlapping PROTAC structures. Of these, 335 (54.9%) of the external decompositions matched at least one accepted manual annotation, whereas 275 (45.1%) did not (Figure 4A). Among the 275 non-matching structures, 231 (84.0%) differed in the warhead assignment, 18 (6.5%) differed in the E3 ligand assignment, and 26 (9.5%) differed in both.

**Figure 4.**
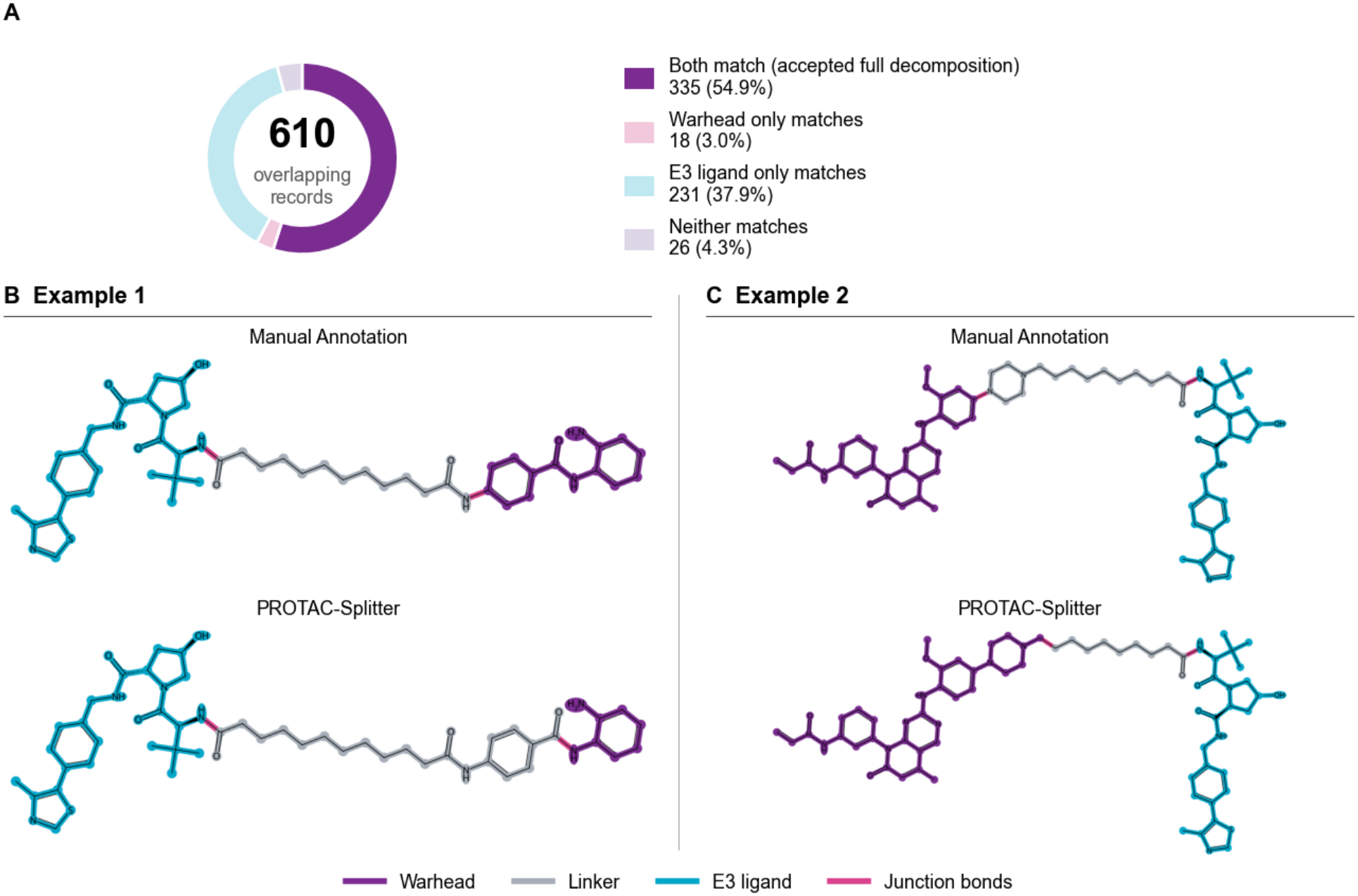
Comparison between manual annotations and external dataset annotations. (A) Among 610 shared PROTACs, 335 (54.9%) matched at least one accepted manual decomposition; the remaining categories distinguish warhead-only, E3-ligand-only, and neither-component matches. (B, C) Examples of differing boundary assignments, with a manual annotation above the PROTAC-Splitter annotation. Purple, gray, and cyan indicate warhead, linker, and E3 ligand, respectively; pink marks junction bonds. Differences do not necessarily indicate chemically unreasonable assignments.

The paired examples illustrate how differences in assigning connecting groups to the warhead or linker can yield alternative component boundaries within the same PROTAC (Figure 4B,C). This variation supports retaining multiple accepted annotations and evaluating recovery beyond the first recommendation.

The PROTAC-Splitter held-out test set provided 4,674 PROTACs absent from the manual annotation dataset for external evaluation. The FragPro GNN matched the external annotation in 19.9% of highest-scoring recommendations and recovered it within the top five recommendations for 62.2% of molecules. On visual inspection, many of the model’s predicted decompositions appeared chemically reasonable despite their disagreement with the external annotations. Two such examples are shown in Supplementary Figure 1.

Source code and a downloadable FragPro application are available through the Schlessinger Lab GitHub (https://github.com/schlessinger-lab/FragPro). The local interface displays ten molecules per page, with the highest-ranked decomposition and five alternatives for each molecule. Users can select an alternative, manually change the junction bonds, approve assignments individually or in bulk, and export reviewed component assignments as a CSV.

## DISCUSSION

FragPro provides a local, user-guided workflow for consistent PROTAC segmentation that combines automated ranking with review of alternative component assignments. Its main practical contribution is the efficient identification of chemically reasonable PROTAC decompositions, supported by an accessible interface for reviewing and exporting annotations. The feature analyses identify complementary contributions from local chemical context and component information, while the annotation comparison demonstrates why exact agreement is not the only measure of utility.

### Representation choice and ranking performance

The GNN achieved the highest observed test top-1 accuracy (Figure 2A), although its advantages over the atom-property and Morgan models were not statistically significant.

Notably, the Morgan model’s lower observed top-1 accuracy relative to the atom-property model suggests that incorporating local chemical context through a fixed fingerprint does not necessarily improve prediction. The GNN embeddings, which also incorporate local context, are learned specifically for decomposition prediction, and therefore may help prioritize features relevant to this task; however, the modest differences on the 110-molecule test set do not establish that one representation will consistently outperform the others.

The precision–recall analysis evaluates how well the model can distinguish accepted decompositions from unaccepted candidate decompositions, whereas top-1 accuracy depends only on which candidate ranks first within each molecule. The Morgan model illustrates this distinction. Despite its lower top-1 accuracy, it had the highest average precision (Figure 2C).

Retaining several predictions improved recovery of accepted decompositions, supporting the use of a shortlist for review rather than relying exclusively on the first prediction.

### Annotation conventions and evaluation

Component boundaries are partly convention-based, and a reference dataset may not enumerate every chemically reasonable decomposition. We hypothesize that this incompleteness, together with variation in annotation conventions, imposes a practical upper bound on exact-match accuracy for decomposition predictions. The agreement analysis illustrates this challenge: 54.9% of the overlapping external annotations matched an accepted manual annotation, despite an average of 3.75 accepted decompositions per molecule in the manual annotation dataset (Figure 4). Most disagreements retained the E3 ligand assignment and differed on the warhead side. This asymmetry is unsurprising: E3 ligands are drawn from a comparatively small set of recurring structures, whereas warheads are structurally diverse and offer fewer recurring boundaries. These differences do not establish that either annotation is preferable; component boundaries reflect annotation conventions and need not uniquely separate atoms involved in protein recognition from those serving a connecting role.

The external evaluation of the GNN reflects the same ambiguity. The GNN correctly predicted the external annotation for 19.9% of highest-scoring recommendations and recovered it within the top five for 62.2% of molecules, compared with 80.9% and 94.5% on the held-out set drawn from our own annotations. This discrepancy in performance is likely due in part to the same differences in annotation conventions that were observed in the earlier comparison. Visual inspection was consistent with this interpretation; many top-ranked predictions appeared chemically reasonable despite disagreeing with the external annotation (Supplementary Figure 1). Exact annotation agreement may therefore be a useful endpoint, but an incomplete one: a prediction that differs from the reference may still propose a reasonable boundary.

Taken together, a model cannot be expected to reproduce a boundary that independent annotation efforts do not place consistently. We therefore trained on multiple accepted decompositions and report recovery among ranked recommendations alongside exact-match accuracy against a single reference.

### Junction and component contributions

We retrained each model from random initialization with only the four junction-atom embeddings as classifier input, dropping the pooled component embeddings, junction-bond features, and atom counts (Figure 3C). Both the encoder and classifier were retrained. Accuracy decreased significantly for the atom-property and GNN models, whose 95% paired-bootstrap intervals for the full-input minus junction-only difference excluded zero; the interval for the Morgan model included zero. In absolute terms the Morgan model and the GNN retained top-1 accuracies of 70.9% and 67.3%, whereas the atom-property model, whose endpoint embeddings describe isolated atoms, fell to 25.5%. Molecular representations used in both models incorporate the chemical environment around each endpoint. In the Morgan model, this context is encoded through fixed circular fingerprints; in the GNN, it is learned through message passing. Neighboring structure therefore appears important for distinguishing junctions composed of otherwise similar atoms.

Figure 3A suggests that three parts of the candidate vector carried most of the signal: the junction-atom embeddings, the linker embedding, and the E3 ligand embedding. The warhead embedding contributed least. Given the limited diversity of E3 ligands across the set, their embedding likely carried helpful information, whereas the warhead–linker boundary appears to have been determined from the junction atoms, as warheads are variable and their specifics beyond the junction site may therefore add little. The models’ reliance on the junction atoms and on the linker and E3 representations, rather than on warhead identity, may support generalization to unfamiliar warhead families.

The GNN was especially sensitive to hydrogen count (Figure 3B). Given that hydrogen count alongside element and hybridization distinguishes an amide nitrogen from a tertiary one, for example, or a methylene from a carbonyl carbon, this sensitivity likely reflects the recognition of linkage chemistry at a candidate junction, as PROTAC linkers are attached through a small set of recurring linkage types. The Morgan model was more sensitive to its fingerprints than to individual atom properties (Figure 3B), consistent with the fingerprints making those properties redundant. These analyses show which features each model relies on, not which chemical information drives its predictions.

### Context in the broader literature

These findings complement studies linking component properties to PROTAC behavior. Poongavanam et al. used simple molecular descriptors to predict cell permeability, with molecular size and lipophilicity among the most informative features.^29^ In a series of nine VHL-recruiting PROTACs, Abeje et al. found that linker composition affected passive permeability and the adoption of folded, less solvent-exposed polar conformations.^11^ These studies illustrate why consistent component boundaries are useful when comparing chemical series. While segmentation scores do not themselves predict degradation or permeability, FragPro supports preparation of the representations used to predict such properties.

### Limitations

There are several limitations of these findings. The test set comprised 110 molecules, and the representative splitting strategy allowed related warheads and warhead clusters to occur across training, validation, and test sets. Performance therefore does not establish generalization to entirely unfamiliar warhead families. The accepted annotations reflect the conventions captured during manual annotation, and the visual inspection was qualitative and performed after model evaluation. Junction-only retraining analyses were also post hoc analyses. Future independent assessment of boundary plausibility would help determine how reliably the observed performance extends beyond this dataset.

### Applications and outlook

FragPro supports local, user-guided PROTAC annotation. It addresses a data-preparation step shared by several computational PROTAC workflows. Component annotations can support extraction of training examples for linker-generation methods such as PROTAC-RL^12^ and preparation of component-level inputs for degradation predictors such as DeepPROTACs.^13^ They also allow warhead, linker, and E3 ligand properties to be compared separately across molecular collections, supporting analyses of component changes associated with degradation or permeability. By producing ranked assignments that can be reviewed and revised, FragPro could make this preparation more reproducible while retaining flexibility in boundary conventions. Local execution also permits component annotation of proprietary molecular structures without transmitting them to an external prediction service or cloud-hosted AI assistant.

The same component-based approach could be explored for other heterobifunctional molecules, such as phosphatase-recruiting chimeras that link target-binding and phosphatase-binding groups.^30^ Applying FragPro to these molecules would require appropriate component labels and retraining rather than direct use of the present PROTAC model.

## AUTHOR CONTRIBUTIONS

**Olivia K. Cullen:** Conceptualization, Methodology, Software, Data curation, Formal analysis, Validation, Visualization, Writing – original draft, Writing – review & editing. **Avner Schlessinger:** Conceptualization, Supervision, Writing – review & editing.

## ACKNOWLEDGMENTS

This work was supported in part by NIH grant R01 HD107528 (to A.S.) and training grants T32 GM154814 and T32 GM146636 (supporting O.K.C.).

The authors thank Dr. Jian Jin and Dr. Yan Xiong for their thoughtful discussions and valuable advice on this project.

## DATA AND CODE AVAILABILITY

Source code, the downloadable FragPro application, and the manually annotated dataset used for model development are available at https://github.com/schlessinger-lab/FragPro.

