## Supplementary Table and Figure for "FragPro for local user-guided PROTAC segmentation"

### Training configurations for the selected models

| Setting | Atom-property | Morgan | GNN |
| --- | --- | --- | --- |
| **Model architecture** | | | |
| Atom input | 23 atom features | 23 atom features + 2,048-bit Morgan fingerprint (radius 2) | 23 atom features |
| Atom encoder | Linear projection + ReLU | Linear projection + ReLU | 4 GINE layers |
| Atom embedding width | 128 | 128 | 64 |
| Candidate vector width | 1,297 | 1,297 | 657 |
| Classifier hidden widths | 256, 64 | 256, 64 | 256, 64 |
| **Optimization and sampling** | | | |
| Learning rate | 0.0003 | 0.0001 | 0.0003 |
| Weight decay | 0.0001 | 0.0001 | 0 |
| Classifier dropout | 0.15 | 0.3 | 0.15 |
| Batch size (molecules) | 8 | 4 | 8 |
| Negatives per positive | 4 | 8 | 2 |
| Difficult negatives (as % of sampled negatives) | 50% | 75% | 25% |
| Gradient clipping (maximum norm) | 1 | 1 | 1 |
| **Training and checkpoint selection** | | | |
| Maximum epochs | 100 | 100 | 100 |
| Early-stopping patience (epochs) | 20 | 20 | 20 |

**Atom features** Each atom was represented by 23 values encoding element, degree, hydrogen count, formal charge, hybridization, aromaticity, and ring membership.

**Training** All models used AdamW and binary cross-entropy with logits. Loss was averaged within each molecule, then across molecules in the batch.

**Table S1**. **Architecture and training settings for the selected FragPro models.** The atom-property, Morgan fingerprint, and graph neural network (GNN) configurations were selected based on the accuracy of the validation top-1 predictions.

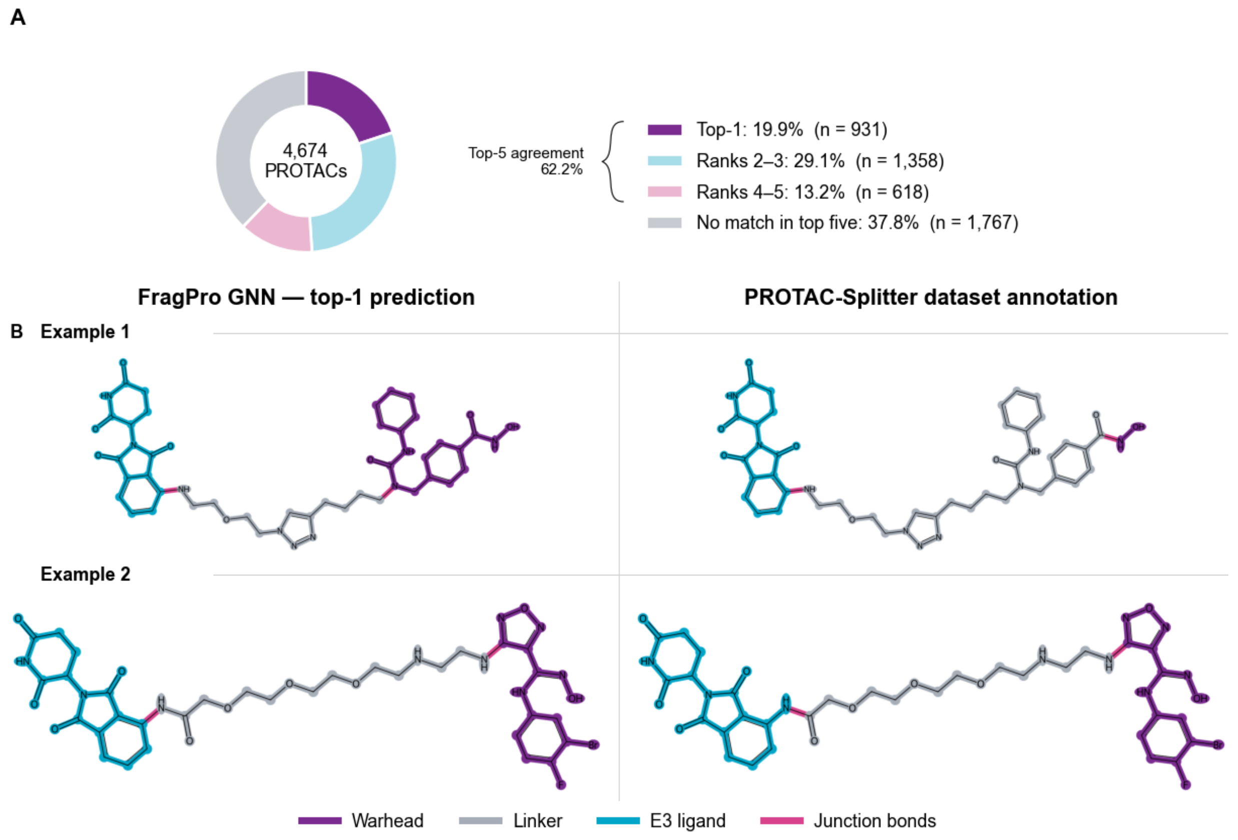


**Figure S1. FragPro prediction performance on an external PROTAC dataset.** (A) Across 4,674 PROTACs absent from the FragPro training dataset, the GNN’s first recommendation matched the recorded decomposition for 19.9% of molecules. A match appeared among the first five recommendations for 62.2%. (B) Two examples in which the GNN’s first recommendation (left) and the external annotation (right) differ in the placement of the junction boundaries. Purple, gray, and cyan denote the warhead, linker, and E3 ligand, respectively; pink marks the junction bonds either predicted (left) or annotated (right).
